# Bile salt deoxycholate induces cell wall precursor supply stress and disrupts bacterial membrane integrity

**DOI:** 10.64898/2026.12.13.773736

**Authors:** Jilong Qin, Yaoqin Hong, Makrina Totsika, Waldemar Vollmer

## Abstract

Bile salts are important host-derived antimicrobials encountered by intestinal bacteria. Although their membrane-disrupting properties are well recognised, their specific effects on cell envelope biogenesis remain poorly understood. Here, we demonstrate that deoxycholate (DOC), but not cholate (CHO), induces a cell wall precursor associated stress response in *Bacillus subtilis*. DOC also causes membrane depolarisation and permeabilisation, but does not directly interact with undecaprenyl mono- or di-phosphate (UndP, UndPP), or lipid II, suggesting an indirect effect on UndP-dependent processes. DOC similarly induces membrane depolarisation and permeabilisation in *Escherichia coli*. Furthermore, DOC, but not CHO, strongly inhibits the growth of an *E. coli* MG1655-S Δ*waaL* mutant, which accumulates UndPP-linked O-antigen (OAg) intermediates. Notably, the inhibitory effect was fully reversed by overexpression of undecaprenyl pyrophosphate synthase (UppS), which increases UndP biosynthetic capacity, providing functional evidence for a link between UndP availability and DOC-induced growth inhibition. DOC exposure also reduces OAg modal chain length in *E. coli*, suggesting that DOC-induced stress also affects UndP-dependent OAg biosynthesis. Together, these findings reveal that DOC-induced membrane dysfunction perturbs UndP availability and consequently affects cell envelope biogenesis, highlighting a previously underappreciated mechanism by which bile salts challenge bacterial envelope homeostasis.

**IMPORTANCE:** Intestinal bacteria encounter bile salts in the gastrointestinal tract and must maintain their cell envelopes to survive this challenging environment. Although bile salts are known to damage bacterial membranes, how this damage affects the essential processes required to build the cell envelope remains poorly understood. This study identifies deoxycholate (DOC), but not cholate (CHO), as a potent disruptor of bacterial membrane function and undecaprenyl phosphate (UndP)-dependent cell envelope biogenesis. Importantly, increasing UndP biosynthesis through UppS overexpression restores the DOC susceptibility phenotype of an *Escherichia coli* mutant defective in O-antigen ligation, providing functional evidence that UndP availability is central to this response. These findings reveal an unexpected connection between bile salt-induced membrane dysfunction and the availability of a lipid carrier essential for bacterial cell wall and surface polysaccharide synthesis. This provides a new perspective for developing antimicrobial strategies against bacteria inhabiting bile-rich environments.

## MAIN

Bile salts are cholesterol metabolites produced in the liver that facilitate intestinal lipid digestion and absorption. Cholate (CHO) and deoxycholate (DOC) are major primary and secondary bile acids in humans, respectively (Fig 1A). Both inhibit bacterial growth, particularly in Gram-positive species, but their molecular target and effects on bacterial cellular processes remain incompletely understood.

**Fig 1.**
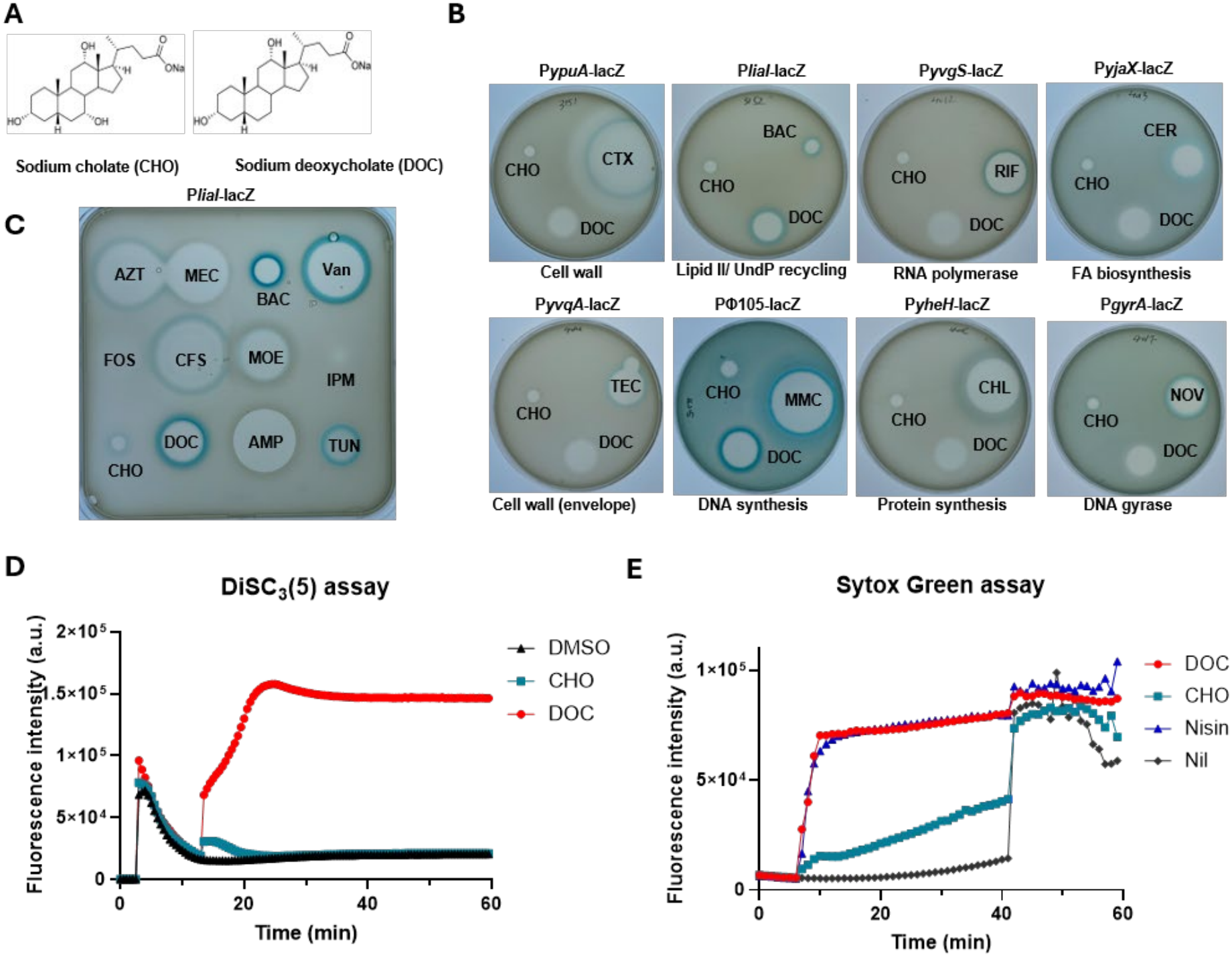
Deoxycholate induces transcriptional responses associated with UndP recycling and DNA synthesis stress, and disrupts membrane integrity in *Bacillus subtilis*. (**A**) Chemical structures of sodium cholate (CHO) and sodium deoxycholate (DOC). (**B-C**) Transcriptional *lacZ* reporter assays in *Bacillus subtilis*. The indicated *B. subtilis* transcriptional *lacZ* reporter strains were grown on LB soft agar plates supplemented with X-gal and challenged with 5 μL of 10% CHO or DOC or the indicated antibiotics (see Materials and Methods). Promoter activation was visualised by the development of blue coloration. (**D**) Membrane depolarisation assay in *B. subtilis*. Mid-exponential-phase *B. subtilis* cells were incubated with 1 μM DiSC_3_(5). Following quenching of the fluorescent signal, the cell suspension was challenged with 0.01% CHO or DOC, and fluorescence was monitored for at least 40 min. DMSO was used as a vehicle control. (**E**) Membrane permeability assay in *B. subtilis*. Mid-exponential-phase *B. subtilis* cells were incubated with 1 μM SYTOX Green, and baseline fluorescence was recorded. The cell suspension was then challenged with 1% CHO or DOC, or 100 μg/mL nisin, and fluorescence was monitored for at least 30 min. At the end of the assay, 0.2% Triton X-100 was added to induce complete membrane permeabilisation.

We first asked which cellular processes were perturbed by CHO and DOC in *Bacillus subtilis*. We used transcriptional *lacZ* reporters for stress responses associated with cell wall biosynthesis (P*ypuA* (1) and P*yvqA*), lipid II/undecaprenyl phosphate (UndP) recycling (P*liaI*) (2), RNA polymerase activity (P*yvgS*) (1), fatty acid biosynthesis (P*yjaX*) (3), DNA synthesis (P*Φ105*) (4), protein synthesis (P*yheH*) (1), and DNA gyrase activity (P*gyrA*) (4). DOC inhibited *B. subtilis* growth more strongly than CHO (Fig 1B). Consistent with a previous report that DOC activated DNA damage responses in a human hepatoma cell line (5), DOC strongly induced the DNA synthesis reporter P*Φ105* in *B. subtilis* (Fig 1B). DOC also induced the lipid II and UndP recycling stress reporter P*liaI* (6), to a level comparable to that elicited by bacitracin (Fig 1B). The antibiotic bacitracin directly binds undecaprenyl pyrophosphate (UndPP) and inhibits its dephosphorylation (recycling) to UndP, the universal carrier lipid for the bacterial cell wall components, including peptidoglycan, wall teichoic acid, capsules and LPS O-antigen. DOC thus intriguingly elicited stress responses associated with DNA synthesis and cell envelope biogenesis, two distinctive cellular processes.

To identify which steps in cell wall biosynthesis might account for the P*liaI* response to DOC, we compared reporter induction by antibiotics with known targets. Antibiotics that target penicillin-binding proteins did not induce strong *PliaI* reporter activity, whereas tunicamycin, which targets phospho-N-acetylmuramoyl-pentapeptide translocase (MraY), induced a moderate response (Fig 1C). In contrast, vancomycin, which binds to lipid II, induced a stress response comparable to those elicited by DOC and bacitracin. Bacitracin and vancomycin are known to directly bind and sequester UndPP and lipid II, respectively, and these interactions were demonstrated here using thin-layer chromatography (Fig S1A). In contrast, neither DOC nor CHO showed detectable interactions with lipid II (Fig S1B), UndPP or UndP (Fig S1C), suggesting that DOC-induced P*liaI* reporter activity was unlikely to result from direct binding to any of these carrier lipid forms.

Given that UndP-dependent biosynthesis and recycling occur at the bacterial membrane, we next investigated the effects of DOC and CHO on the membrane. Membrane depolarisation was assessed using the voltage-sensitive dye DiSC_3_(5), while membrane permeabilisation was evaluated by measuring the uptake of the fluorescent molecule SYTOX Green, which binds to intracellular DNA. Intriguingly, DOC, but not CHO, induced strong membrane depolarisation (Fig 1D) and permeabilisation (Fig 1E). The membrane-permeabilising effect of DOC was comparable to that of Nisin, a lipid II binding antimicrobial known to form pores in the membrane. The findings raise the possibility that DOC-induced membrane disruption perturbs UndP availability, potentially accounting for the strong induction of the P*liaI* reporter.

Gram-negative bacteria generally exhibit greater resistance to bile salts than Gram-positive bacteria, largely due to the presence of an outer membrane that acts as a permeability barrier against antimicrobials. We previously reported that prolonged growth of the model strain *E. coli* K-12 MG1655-S, in which O antigen (OAg) production had been restored, in LB medium supplemented with DOC selected for inactivating mutations in genes involved in OAg biogenesis (7). Furthermore, OAg-producing *E. coli* was unable to grow on DOC-supplemented media when OAg intermediates accumulated in the periplasm following inactivation of OAg ligase gene *waaL* (MG1655-S Δ*waaL*), resulting in sequestration of UndP from recycling (7, 8). Interestingly, CHO does not inhibit the growth of MG1655-S Δ*waaL* (Fig 2A).

**Fig 2.**
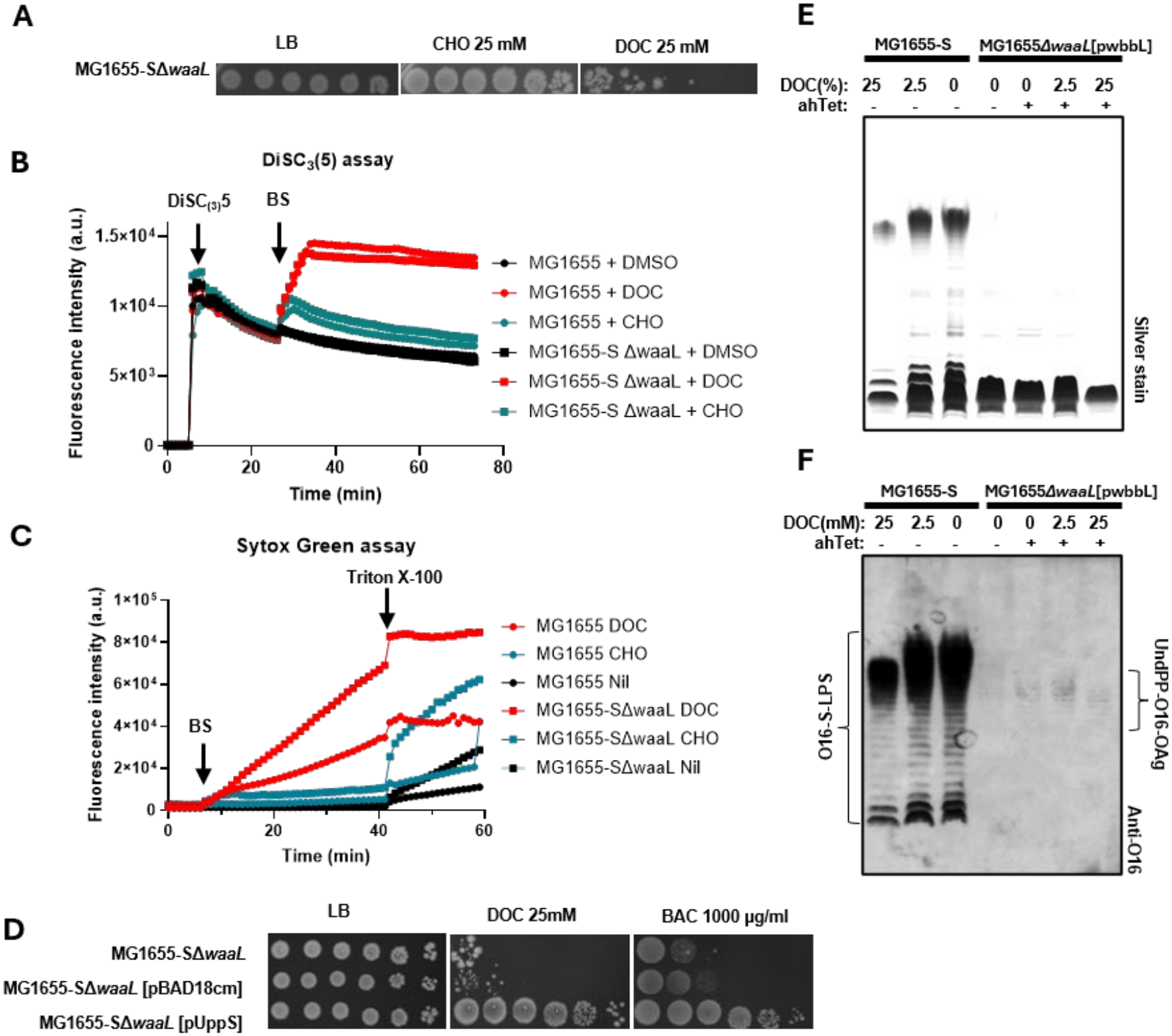
Deoxycholate disrupts membrane integrity and alters OAg chain lengths in *E. coli*. (**A**) Cell viability spotting assays. The indicated bacterial strains were subjected to 10-fold serial dilutions, and 4 μL of each dilution was spotted onto LB agar plates supplemented with the indicated antimicrobials. (**B**) Membrane depolarisation assay in *E. coli*. Mid-exponential-phase *E. coli* cells were incubated with 1 μM DiSC_3_ (5). Following quenching of the fluorescent signal, the cell suspension was challenged with 0.1% CHO or DOC, and fluorescence was monitored for at least 40 min. DMSO was used as a vehicle control. (**C**) Membrane permeability assay in *E. coli*. Mid-exponential-phase *E. coli* cells were incubated with 1 μM SYTOX Green, and baseline fluorescence was recorded. The cell suspension was then challenged with 1% CHO or DOC, and fluorescence was monitored for at least 30 min. At the end of the assay, 0.2% Triton X-100 was added to induce membrane permeabilisation. (**D**) Cell viability spotting assays performed as described in (A). (**E**) Silver staining analysis of LPS from *E. coli*. The indicated *E. coli* strains were grown to an OD_600_ of 0.8 in the absence or presence of 2.5 or 25 mM DOC. Where indicated, anhydrotetracycline (ahTet; 50 ng/mL) was added, and cultures were incubated for a further 40 min. LPS was subsequently prepared and analysed by silver staining. (**F**) Western immunoblot analysis of O16 OAg using samples corresponding to those analysed in (E).

We further confirmed that DOC, but not CHO, induced membrane depolarisation and permeabilisation in OAg-deficient MG1655 and the UndPP-OAg-accumulating mutant MG1655-S Δ*waaL* (Fig 2B-C). Notably, DOC-induced membrane permeabilisation was more pronounced in MG1655-S Δ*waaL* than the naturally *wbbL*-deficient MG1655, suggesting that the accumulation of UndPP-OAg renders bacterial membrane more susceptible to DOC-induced damage. The accumulation of UndPP-OAg sequesters UndP, limits its availability for recycling and thereby affects peptidoglycan biosynthesis (9). Given that DOC induced an UndP recycling-associated stress response in *B. subtilis*, we reasoned that the hypersensitivity of MG1655-S Δ*waaL* to DOC might also be associated with limited UndP availability. Indeed, overexpression of *uppS*, which encodes UndPP synthase and increases the biosynthetic capacity of the UndP pool, restored the DOC resistance of MG1655-S Δ*waaL* (Fig 2D). As expected, *uppS* overexpression also markedly increased resistance to bacitracin, an antibiotic that targets UndPP. During the preparation of this manuscript, May *et al*. confirmed that the DOC sensitivity of MG1655-S Δ*waaL* results from UndP limitation (10). Together, these findings suggest that DOC affects UndP availability in the Gram-negative model organism *E. coli*.

Consistent with UndP limitation, growth of OAg-producing MG1655-S in 25 mM DOC reduced the modal OAg chain lengths of its OAg-substituted LPS (termed smooth LPS), as shown by silver staining and anti-O16 immunoblotting (Fig 2E-F). A similar modal chain length reduction occurred in pre-ligation UndPP linked OAg upon brief *wbbL* induction in MG1655 Δ*waaL* [pWbbL] (Fig 2E-F). These shifts are consistent with our previous finding that severely restricting substrate supply reduced the modal OAg chain length by two to three repeat units (11). Conversely, the LPS gel presented by May *et al*. (10) appeared to show a shift towards longer OAg chains upon *uppS* overexpression. Together, these observations suggest that DOC limits the availability of UndP for polysaccharide biosynthesis. This interpretation is consistent with our previous observation that DOC sensitised OAg-producing *E. coli* to vancomycin (7), as both antimicrobials independently interfere with UndP recycling, suggesting that the physiological stress imposed by bile salts could potentially be exploited to enhance the activity of antimicrobials targeting UndP recycling or biosynthesis.

The exact mechanism by which DOC affects the cellular UndP pool remains unresolved. We consider two possibilities. First, DOC may alter the physical and biochemical properties of the bacterial cytoplasmic membrane, thereby disrupting the membrane environment required for efficient UndP recycling and limiting the lipid carrier available for cell envelope biogenesis. Second, DOC may perturb the electron transport and consequently altering cellular redox homeostasis (12). If this perturbation compromised the Fe-S-dependent enzymes in the MEP pathway, including IspG and IspH (13-18), it could reduce the supply of isoprenoid precursor for *de novo* UndP biosynthesis to explain the rescue by *uppS* overexpression (19, 20). Either mechanism could restrict the supply of UndP shared by peptidoglycan and surface polysaccharide biosynthesis. Overall, the OAg chain-length changes observed in this work suggest that bile salts affect how gut bacteria build their surfaces while maintaining cell wall integrity, with potential consequences for their interactions with the host, neighboring microbes and bacteriophages. Thus, bile salts may act not only as host-derived antimicrobial stressors but also as environmental factors shaping bacterial envelope physiology and ecological interactions.

## Materials and Methods

### Bacillus subtilis stress reporter assay

*Bacillus subtilis* reporter strains (supplementary Table S1) were grown to OD_600_ between 0.4-0.8. A 100 μl of culture was then mixed with 3 ml of warm LB soft agar (0.75%, w/v) and overlaid on top of solidified LB agar supplemented with 100 μg/ml X-gal. Antimicrobials (5 μl) were then spotted directly onto the solidified soft agar, and the plates were incubated overnight. Antimicrobials used in the assay were cefotaxime (CTX), 25 mg/ml; bacitracin (BAC), 100 mg/ml; rifampicin (RIF), 2 mg/ml; cerulenin (CER), 2 mg/ml; teicoplanin, (TEC), 2 mg/ml; mitomycin C (MMC), 2 mg/ml; chloramphenicol (CHL), 25 mg/ml; novobiocin (NOV), 2 mg/ml; aztreonam (AZT) 0.5 mg/ml; mecillinam (MEC), 0.5 mg/ml; vancomycin (VAN), 100 mg/ml; fosfomycin (FOS), 5 mg/ml; cefsulodin (CFS), 5 mg/ml; moenomycin (MOE), 5 mg/ml; imipenem (IMP), 5 mg/ml; ampicillin (AMP), 100 mg/ml; tunicamycin (TUN), 5 mg/ml; sodium cholate (CHO), 100 mg/ml; sodium deoxycholate (DOC), 100 mg/ml.

### Membrane evaluation assays

Membrane depolarisation assay was performed as described previously (21). Briefly, bacterial strains grown to OD_600_ of 0.5 were adjusted to OD_600_ of 0.2 in LB supplemented with 0.5 mg/ml BSA. Cell background fluorescence was measure with 610 ± 5 nm excitation, and 660 ± 5 nm emission prior to the addition of 1 μM DiSC_3_(5). Once fluorescence was quenched, cell suspension was challenged with antimicrobials and fluorescence was measured for at least 40 min.

Membrane permeability assay was performed as described previously (22). Briefly, bacterial strains grown to OD_600_ of 0.5 were adjusted to OD_600_ of 0.2 in M9 media supplemented with 1 μM SYTOX green. Fluorescence was measured with excitation at 504 nm and emission at 523 nm for 5-10 minutes before addition of antimicrobials. Fluorescent was measure for at least 30 min, and at the end of the experiment, 0.2% Triton X-100 was added to disrupt cells.

### Cell viability spotting assay

Cell viability assay was described previously (7). Briefly, *E. coli* strains grown overnight were adjusted to OD_600_ of 1 and 10-fold serial diluted prior to the spotting (4 μL) onto LB agar supplemented with indicated antimicrobials. Plates were incubated overnight at 37 °C.

### LPS analysis and immunoblotting

LPS silver staining and immunoblotting with anti-O16 antiserum was performed as described previously (23). Briefly, 10^9^ bacterial cells were collected and lysed in the presence of proteinase K, and the crude cell lysis containing LPS were separated with SDS-PAGE and stained exactly following the protocol described previously (24). Separated LPS were then transferred onto nitrocellulose membrane and detected with anti-O16 antiserum (SSI Diagnostica, #SSI85012).

## Acknowledgement

We acknowledge the Prof. Jeffery Errington (University of Sydney) and Prof. Henrik Strahl (Newcastle University) for sharing *B. subtilis* reporter strains. We also thanks Prof Strahl for technical advice on membrane permeability and depolarisation assays.

## Author contribution

JQ: Conceptualization, Funding acquisition, Investigation, Data curation, Formal analysis, Interpretation, Writing – original draft. YH: Formal analysis, Writing – review & editing. MT: Writing – review & editing. WV: Funding acquisition, Formal analysis, Writing – review & editing.

