## Supplementary File for "Bile salt deoxycholate induces cell wall precursor supply stress and disrupts bacterial membrane integrity"

**Supplementary Table S1. Bacterial Strains**

| Strains | Description | Source |
| --- | --- | --- |
| *B. subtilis* P*yvgS-lacZ* | P*yvgS-lacZ* reporter strain for RNA polymerase targeting antibiotics - Rifampicin | Prof. Jeffery Errington (1) |
| *B. subtilis* P*yjaX-lacZ* | P*yjaX-lacZ* reporter strain for fatty acid synthesis targeting antibiotics - Cerulenin | Prof. Jeffery Errington (2) |
| *B. subtilis* P*yvqA-lacZ* | P*yvqA-lacZ* reporter strain for Cell wall (cell envelope) targeting antibiotics - Teicoplanin | Prof. Jeffery Errington |
| *B. subtilis* P*Φ105-lacZ* | P*Φ105-lacZ* reporter strain for DNA synthesis targeting antibiotics - Mitomycin C | Prof. Jeffery Errington (3) |
| *B. subtilis* P*yheH-lacZ* | P*yheH*-lacZ reporter strain for protein synthesis targeting antibiotics - Chloramphenicol | Prof. Jeffery Errington (1) |
| *B. subtilis* P*liaI-lacZ* | P*liaI*-lacZ reporter strain for lipid II/UndP recycling targeting antibiotics - Bacitracin. | Prof. Jeffery Errington (4) |
| *B. subtilis* P*gyrA-lacZ* | P*gyrA*-lacZ reporter strain for Gyrase targeting antibiotics - Novobiocin. | Prof. Jeffery Errington (3) |
| *B. subtilis* P*ypuA-lacZ* | P*ypuA-lacZ* reporter strain for Cell wall targeting antibiotics - Cefotaxime. | Prof. Henrik Strahl von Schulten (1) |
| MG1655 | Wild-type *E. coli* K-12 | (5) |
| MG1655-S | *wbbL*-restored MG1655 | (5) |
| MG1655-S *ΔwaaL::frt* | OAg ligase knockout in MG1655-S | (5) |

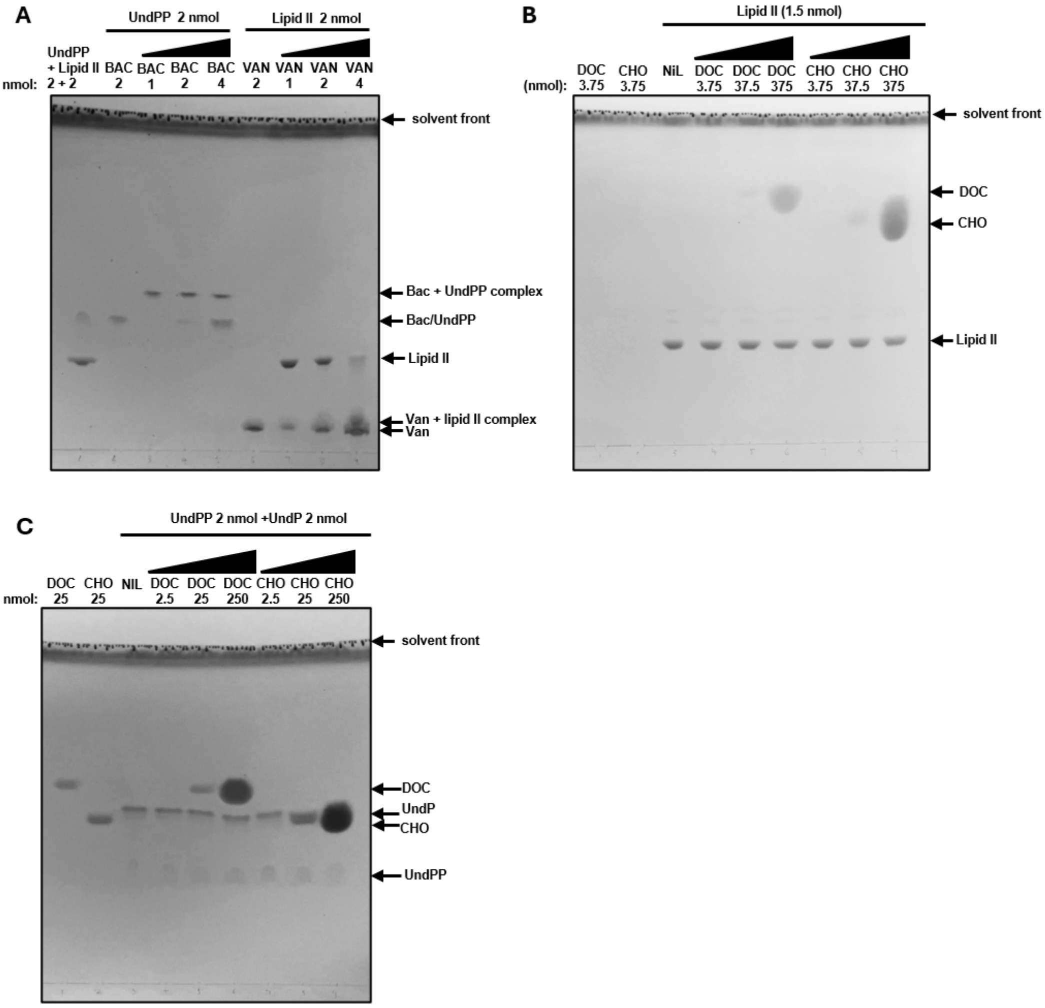



**Supplementary Fig S1. Thin-layer chromatography analysis of the interactions between bile salts and Lipid II, undecaprenyl phosphate, and undecaprenyl pyrophosphate.** The indicated lipids (Lipid II, UndP, or UndPP) were spotted onto TLC plates and air-dried. Where indicated, vancomycin or bacitracin (A), or CHO and DOC (B–C), were subsequently spotted at the same positions and air-dried. The lipids were then separated using a solvent system consisting of water, ammonia, methanol, and chloroform (10:1:48:88, v/v/v/v). Following chromatography, the plates were developed in a chamber saturated with iodine vapour.
